# Data scaling consistently improves zero-shot prediction of antibody variant effects

**DOI:** 10.64898/2026.12.01.770605

**Authors:** David Noble, Nick Altieri, Joseph L. Harman, Davis Goodnight, Colleen Shikany, Alexander Eng, Kerry L. McGowan, Leah J. Homad, Veronika Thost, Maxim Secor, Andrei Kamenski, Anna U. Macintyre, Yann Waltenspühl, Cameron Cordray, Samer Halabiya, Charles Lin, Mackenzie Goodwin, Shyam Gandhi, Jendrik Schöppe, Kristine K. Deibler, Randolph M. Lopez, David A. Younger, Adrian W. Lange, Ryan O. Emerson, Natasha Murakowska

**Affiliations:** A-Alpha Bio, 2101 4th Ave, Seattle, WA 98122, USA; Research and Development, Novo Nordisk US R&D, 60 Sylvan, Waltham MA, 02451 USA; Research & Development, Novo Nordisk R&D Digital Hub, Pancras Rd, London N1C 4AG, UK; Research and Development, Novo Nordisk A/S, Novo Nordisk Park, 2760 Måløv, Denmark

## Abstract

Generative models can design antibodies *de novo*, but initial designs typically bind weakly and require downstream optimization to produce drug-like molecules with high affinity. Predicting how substitutions change affinity for a given antibody-antigen system would enable this refinement *in silico* with a single round of validation. Here we use AlphaSeq to measure local affinity landscapes for 111 scFv–antigen complexes spanning 67 antigens, quantifying 107,675 single-amino-acid variant affinities and finding that each parental antibody tested is a single substitution away from a binder at least 2-fold stronger. We use these data to benchmark a panel of unsupervised models and to train affinity regressors evaluated on unrelated systems held out from training. LASSI, a lightweight regressor trained on these data, outperforms all unsupervised methods, and its performance scales log-linearly with the number of training systems, at approximately 0.02 Spearman *ρ* per doubling. Measuring local affinity landscapes at scale is therefore a direct route to better zero-shot models, and a step toward *in silico* refinement of *de novo* designed antibodies. We release ten of these landscapes as an open dataset for the community at https://huggingface.co/datasets/aalphabio/local-affinity-landscapes.

## Introduction

Recent advances in generative protein modeling have made it increasingly possible to effectively design antibodies *de novo*, allowing precise epitope targeting and accelerating the antibody discovery process [1–9]. However, such *de novo* hits are often weak and have suboptimal developability properties. There is not yet a compelling *in silico* alternative to the substantial engineering typically undertaken to convert an initial hit into a clinically viable candidate. This conversion is critical, as reflected by its increasing prevalence in benchmarking studies [10, 11].

Another line of recent computational work has led to highly effective lab-in-the-loop approaches for hit-to-lead antibody optimization. Such models, trained on *in vitro* variant data specific to a candidate antibody, can predict the effects of further variants well. Results from lab-in-the-loop antibody optimization are consistently impressive, often demonstrating 10–100 × improvements in on-target affinity and gains in developability characteristics such as expression titer or thermostability. This implies that initial hits are almost always far inferior to variants separated from the initial hits by only a handful of targeted mutations [12–19]. Impressive results notwithstanding, such methods are only suitable for a small number of selected hits; they cannot be applied to *de novo* binders during the initial design phase due to the need for candidate-specific fine-tuning data.

Our goal in the present study is to demonstrate proof-of-concept for effective zero-shot antibody optimization, i.e. the identification of local, more optimal antibody sequences given an initial hit and without any candidate-specific data generation. Such a capability would allow an initial round of *in silico* binder optimization even before hit screening, boosting *de novo* design models by improving the affinity of computationally designed candidates, or improving developability while controlling affinity.

From a modeling perspective, optimization requires that models predict how changes in a protein sequence, relative to the parent, influence binding strength. Even single amino acid substitutions can produce large and context-dependent effects, particularly in the complementarity-determining regions (CDRs) that form the antibody-antigen interface. These effects define a “local affinity landscape” around a parental antibody-antigen system: each neighboring sequence differs slightly from the parent (e.g., one amino acid substitution) and is associated with a corresponding change in binding.

Protein language models learn representations from evolutionary sequence data that have been used to predict such variant effects on many protein phenotypes without task-specific supervision [20, 21]. Structure-conditioned sequence models similarly capture relationships of protein backbones with compatible amino-acid sequences, and antibody-specific models have extended this to immunoglobulin structures [22–24]. Supervised methods have also been developed, but their generalization is constrained by the availability and diversity of experimental measurements. Performance out-of-distribution from a well-sampled protein or interaction is often substantially lower than performance on a previously seen molecular system [25–27].

Progress towards reliably performant zero-shot models has been limited by a scarcity of antibody-antigen affinity datasets. Publicly available measurements are generally sparse across antibody-antigen systems and are derived from numerous experimental formats on a small number of well-studied complexes. Deep mutational scanning can densely sample individual proteins, but few molecular systems exist in the literature [12, 14, 28]. Existing resources often provide depth with a small number of landscapes, or sparse coverage across many systems. This makes it difficult to assess whether models effectively extrapolate beyond familiar landscapes.

In this work, we leverage AlphaSeq [29], a high-throughput yeast-based platform for measuring protein-protein interactions, to generate a collection of densely sampled local antibody-antigen affinity landscapes. The dataset comprises quantitative measurements from 111 scFv antibodies derived from structurally characterized antibody-antigen complexes, each paired with its native antigen, along with approximately 1,000 single-amino-acid substitution variants for each.

We use these data to evaluate whether current sequence- and structure-based protein models encode sufficient information to accurately rank local affinity effects without affinity-specific training. We also train LASSI (**L**ayer-wise **A**nchored **S**ubstitution **S**coring for **I**mmunoglobulins), a lightweight regression head on frozen ESM3 embeddings, to predict the effect of a substitution from the antibody sequence alone (LASSI-seq) or from the antibody-antigen complex (LASSI-struct). When holding out entire antibody-antigen systems, both LASSI variants perform better than any pretrained model (mean Spearman *ρ* of 0.55 and 0.58, versus 0.37 for the best pretrained model). To examine the relationship between dataset size and performance, we train LASSI on increasing numbers of local affinity landscapes. We find that zero-shot performance rises log-linearly, by roughly 0.02 in *ρ* per doubling of training landscapes, and does not yet plateau at the largest training size we examine. This demonstrates that affinity measurements from local antibody-antigen affinity landscapes carry transferable information and that measuring more local affinity landscapes is a direct route to better models for *in silico* zero-shot antibody optimization.

## Results

### AlphaSeq measures heterogeneous local affinity landscapes across 111 antibody-antigen systems

We used AlphaSeq to measure single-substitution variants of 111 parental scFvs, each paired with its cognate antigen, across three experiments (Fig. 1A). The systems span 67 antigens, and all but three derive from antibody-antigen complexes in the PDB. Each system combines a near-saturating scan of the CDRs, with up to 18 substitutions per position (avoiding mutations to cysteine), and an alanine and conservative-substitution scan of the framework. Of the 126,833 variants measured, 107,675 (84.9%) resulted in a quantitative affinity measurement, a median of 988 per system. The remaining 19,158 (15.1%) had no observed binding, consistent with weak affinity but unquantifiable; we keep these as their own outcome class rather than excluding them. For quantified variants, delta affinity is the change (log_10_) in affinity relative to the median of the parental replicates measured alongside them.

**Figure 1.**
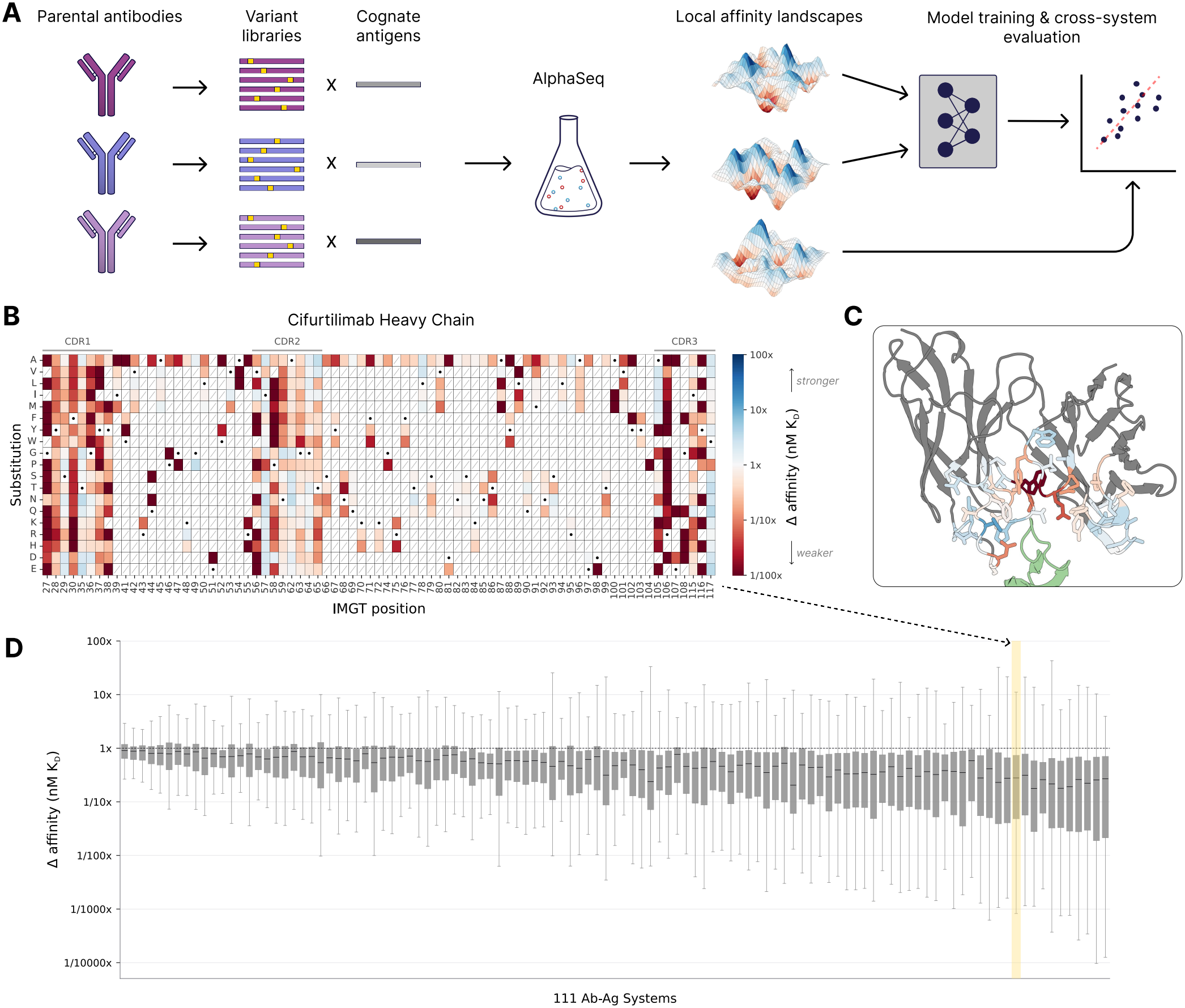
Dataset Overview. **(A)** Schematic workflow. Variant libraries were constructed for each of 111 parental antibodies, and variant binding to cognate antigens was measured with AlphaSeq, yielding a local affinity landscape for each antibody-antigen system. Landscapes were used to train models, and to evaluate them on held-out systems. **(B)** Effects of all measured single substitutions in the heavy chain of one parental scFv, cifurtilimab, which binds to CD40. Rows are substituted amino acids, columns are IMGT positions, and the CDRs are marked. Color shows the change in *K*_D_ relative to the parent on a log_10_ scale clipped at 100-fold, with blue indicating stronger and red weaker binding. For framework residues, only conservative mutations and substitutions to alanine were tested. Black dots mark the parental residue, and crossed cells were not measured. **(C)** Co-crystal structure of the same antibody (dark gray) and antigen (green). CDR side chains are displayed as sticks and colored on the same scale by the strongest improvement observed among the substitutions measured at that residue. **(D)** Distribution of the delta-affinities across each of the 111 local affinity landscapes, ordered by mean. The dashed line marks the affinity of the parent, and tick labels give fold change in *K*_D_. Each box summarizes the quantified variants of one system (median *n* = 988 variants per system, 107,675 variants in total).

Within a local affinity landscape, effects are strongly position specific. In the heavy chain of cifurtilimab, some CDR positions tolerate none of the substitutions tested: at G27, Y28, R106 and Y116, every quantified substitution weakens binding by more than 2-fold. At other CDR positions, such as I57, G64 and W117, most substitutions are tolerated, leaving binding within 2-fold of the parent or improving it. Both kinds of position also occur in the framework, where only conservative substitutions and alanine were tested: no tested substitution is tolerated at W41, Q44 or R55, whereas each one is tolerated at A45, Q69 and N82 (Fig. 1B). Improvements are also present: mapping the best substitution at each CDR residue onto the co-crystal structure shows that 23 of the 39 side chains have at least one strengthening substitution, 14 of them by 2-fold or more (Fig. 1C).

Landscapes also differ markedly between systems (Fig. 1D). Among quantified variants, the median substitution weakens binding by 1.1- to 5.6-fold depending on the system, and 7.5% to 39.0% of a system’s variants bind more tightly than the parent. Every parental antibody nonetheless has room for improvement: all 111 systems contain a variant at least 2-fold stronger than the parent, 69 of 111 contain a variant at least 10-fold stronger, and the best variant in each system has a median of 12-fold stronger binding than the parent antibody.

### Substitution effects depend on antibody region, structural context and amino-acid identity

We pooled all 126,833 variants and compared outcomes by antibody region, structural context and amino-acid identity to understand how antibody mutations impact binding broadly (Fig. 2). In AlphaSeq, binding between a displayed scFv and antigen drives yeast mating, and affinity is estimated from the frequency of the resulting diploids. For some variants, no diploids were observed, so no point estimate of affinity could be calculated. We refer to these as having no observed binding (censored) and are counted as neither stronger nor weaker. Across variants, affinity weakening is much more common than improvement (Fig. 2A). Of all variants, 18.8% are nominally stronger than the parent while 66.1% are quantifiably weaker (40.1% by at least 2-fold); the remaining 15.1% show no observed binding. Large improvements are rare: only 3.2% of variants bind at least 2-fold stronger and 0.12% at least 10-fold stronger though, as noted above, every system has at least one 2-fold improvement.

**Figure 2.**
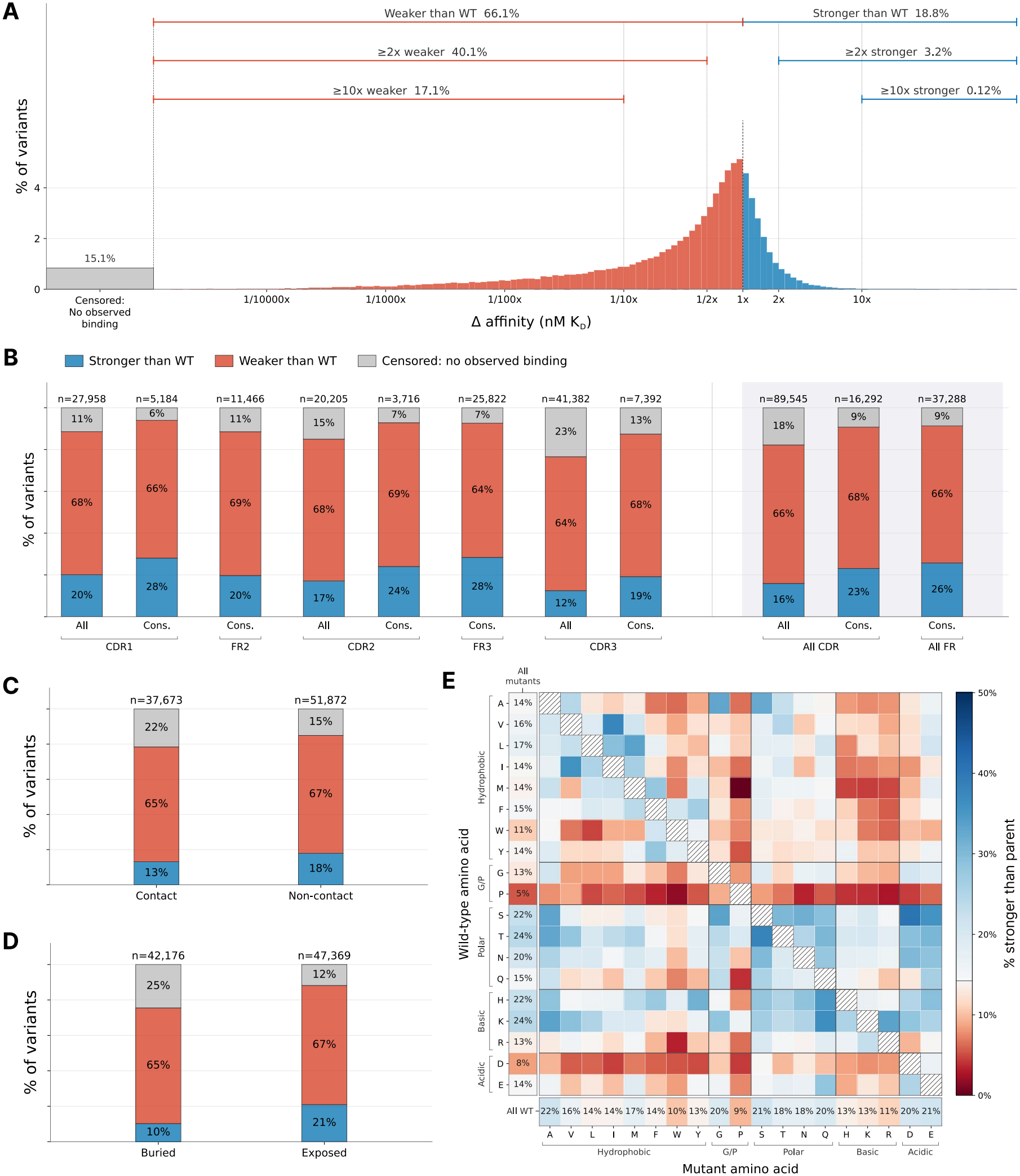
Summary of Variant Effects. Effects of single-amino-acid substitutions, expressed as the fold change in *K*_D_ relative to the parental antibody (WT). **(A)** Distribution of effects across all variants. Blue indicates stronger binding (*K*_D_ below the parental value) and red indicates weaker binding. Variants with no observed binding (19,158 of 126,833; 15.1%) lack point estimates; they are shown as the grey bar and counted in the denominator of every percentage, but not as stronger or weaker. **(B)** Outcomes across antibody regions for all substitutions (All) and the conservative subset (Cons.; substitutions to alanine or within a residue class). Framework substitutions are all conservative. **(C)** Effects of CDR substitutions at residues in contact with the antigen (heavy-atom distance *≤* 5 Å) or outside the contact interface (*>*5 Å). **(D)** Effects of CDR substitutions at buried residues (relative solvent-accessible surface area *<*0.2) or exposed residues (*≥* 0.2). **(E)** Percentage of variants stronger than parental for each amino acid pair among CDR substitutions. Blue indicates a higher share of stronger variants and red a lower share, with white marking the median pair (14%). The marginals give the corresponding percentages across all variants with each mutant or parental amino acid, respectively.

Improvement rates also differ among antibody regions (Fig. 2B). Substitutions in CDR3 improve binding least often (12%, compared with 17% in CDR2 and 20% in CDR1), and conservative CDR substitutions improve binding more often than CDR substitutions overall (23% versus 16%). Framework substitutions, all of which are conservative, improve binding in 26% of variants overall, slightly more often than conservative CDR substitutions (23%), and more often in FR3 than in FR2 (28% versus 20%). Improvement rates also vary with structural context (Fig. 2C–D). Among CDR substitutions, those at antigen-contacting residues improve binding less often than those at non-contact residues (13% versus 18%), and those at buried residues less often than those at exposed residues (10% versus 21%). The fraction of substitutions that measurably weaken binding was similar in all four of these groups (65–67%).

Finally, outcomes are also shaped by amino acid identity (Fig. 2E). Substitutions away from lysine, threonine, serine or histidine improve binding most often (22–24% of variants), whereas substitutions away from proline or aspartate rarely do (5% and 8%). Among mutant residues, alanine, glutamate, serine and aspartate are the most likely to improve affinity (20–22%), and proline, tryptophan and arginine the least (9–11%).

### Training on affinity landscapes improves zero-shot prediction beyond pretrained models

We next asked whether a model can predict how a proposed variant changes affinity for an antibody-antigen system on which it has no data. To this end, we evaluated models in a zero-shot setting; systems were assigned to ten folds grouped by antigen, so that every antigen and antibody occurs in exactly one-fold and each system is scored by a model that has not seen its antigen or antibody. Pretrained models and baselines, which received no AlphaSeq labels for supervision, included BLOSUM62, ESM2 (35M to 3B parameters), AbLang2, ProteinMPNN and ESM3. ProteinMPNN and ESM3 were run on the antibody alone (monomer) or together with its antigen (complex), and ESM3 was given either sequence or structure input. LASSI-seq and LASSI-struct are lightweight regression heads on frozen ESM3 representations, trained on AlphaSeq from the antibody sequence alone or from the complex sequence and structure, respectively. Models were trained and evaluated only on the 107,675 variants with a quantified affinity; the 19,158 variants with no observed binding have no affinity estimate and were excluded, so rankings reflect variants that retain measurable binding. For each of the 111 systems we computed the Spearman correlation (*ρ*) between predicted and measured affinity change; the area under the precision-recall curve (AUPR) for identifying improving variants; and the median measured affinity gain among the 24 top-ranked variants (intended to simulate results one might observe in a 24-well plate experiment); we report means across systems (Fig. 3).

**Figure 3.**
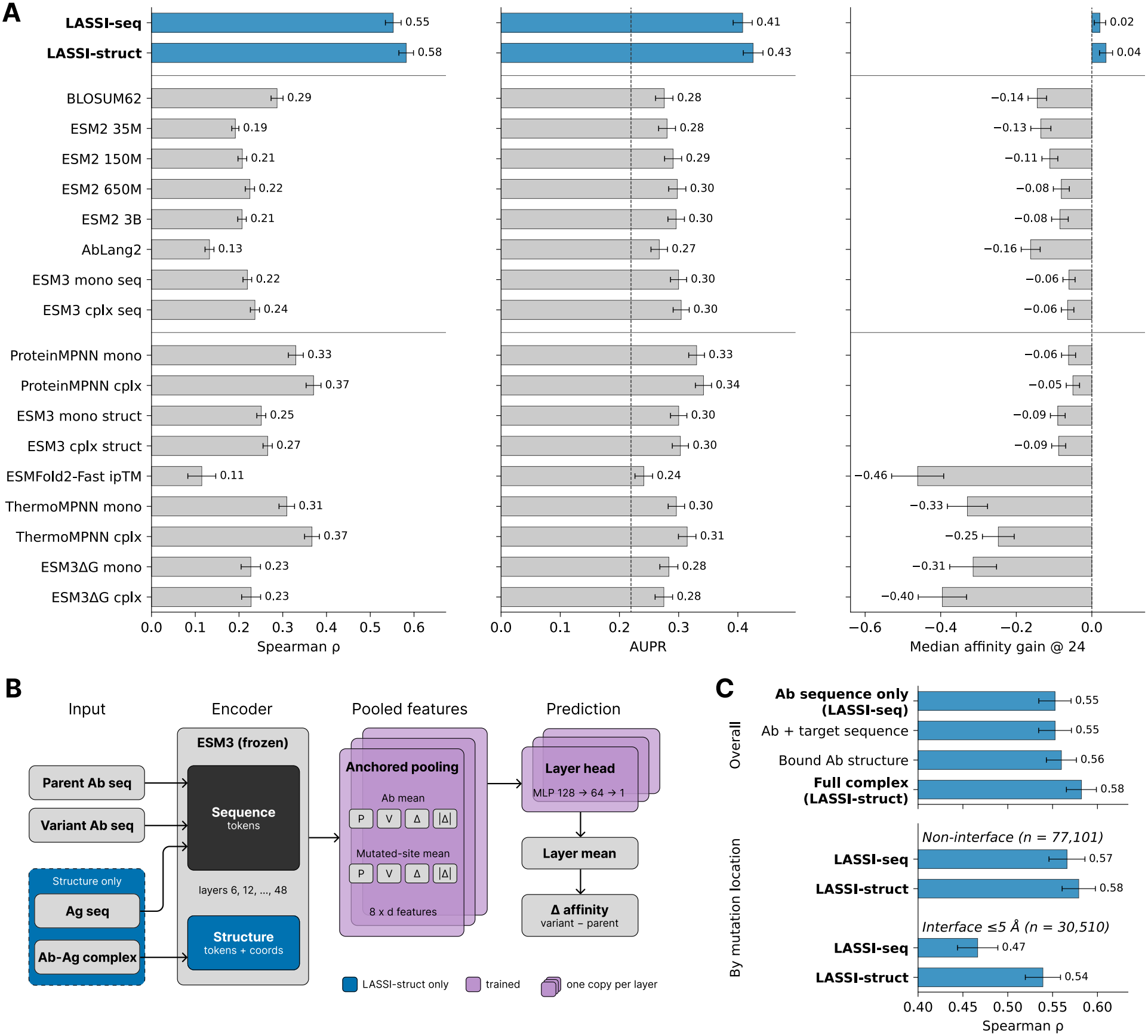
Model Evaluation. **(A)** Performance across systems in 10-fold cross-validation grouped by antigen. Panels show Spearman correlation, AUPR for identifying variants stronger than the parent (dashed line, chance), and median affinity gain among the 24 top-ranked variants. Bars show means across systems with 95% confidence intervals. LASSI-seq and LASSI-struct (blue) were trained on affinity landscape data from antibody-antigen systems in the train split; all other models (grey) are pretrained and grouped by sequence or structure input: mono, antibody alone; cplx, antibody with antigen. **(B)** LASSI architecture. Frozen ESM3 embeddings of the parent and variant antibodies (plus the antigen sequence and complex structure for LASSI-struct) are pooled, and a trained per-layer head predicts the change in affinity, averaged across layers. **(C)** LASSI input ablation: mean per-system Spearman correlation overall (top) and for variants at non-interface versus interface positions (within 5 Å of the antigen; bottom). Error bars show 95% confidence intervals.

Pretrained models carry limited signal, with mean *ρ* between 0.13 and 0.37, AUPR between 0.27 and 0.34, and top-ranked selections that are on average weaker than the parent. Input type separated the models more than any other factor: ProteinMPNN, which conditions on backbone structure, is the strongest pretrained scorer (*ρ* = 0.37 with the complex and 0.33 with the monomer) and exceeds the sequence-input ESM3 models by 0.134 to 0.151. Supplying ESM3 with structure raises *ρ* by only 0.029 to 0.032 and does not improve AUPR for the selection of top-ranked variants. Adding the antigen improves *ρ* for both ProteinMPNN and ESM3, but by a larger margin for ProteinMPNN (0.041, 95% CI 0.036–0.046) than for ESM3 (0.017 with sequence and 0.014 with structure).

Among sequence-only models, scale helps only to a point: ESM2 improved from 0.19 *ρ* at 35M parameters to 0.22 at 650M (difference 0.033, 95% CI 0.027–0.039) but falls to 0.21 at 3B (difference *−*0.018 relative to 650M, 95% CI *−*0.022 to *−*0.014), with AUPR and top-ranked selection saturating at 650M. Even the best ESM2 model scored below BLOSUM62 in *ρ* (0.29; difference 0.062, 95% CI 0.050–0.075), although ESM2 models of at least 150M parameters are better in AUPR and top-ranked selection. Scale alone therefore does not overcome a simple substitution matrix at ranking variants. Finally, the antibody-specialized AbLang2 (*ρ* = 0.13) is the weakest model on all three metrics; every ESM2 model exceeded it by 0.059 to 0.092 in *ρ*.

Models trained on AlphaSeq affinity landscapes show improved cross-system performance on all three metrics. LASSI-seq reaches *ρ* = 0.55 and AUPR = 0.41, and LASSI-struct reaches *ρ* = 0.58 and AUPR = 0.43. These values exceed those of ProteinMPNN with the complex, the best pretrained model, by 0.18 (95% CI 0.16–0.20) and 0.21 (95% CI 0.20–0.23) in *ρ*, and exceed zero-shot ESM3 on the same backbone by 0.317 to 0.334. Top-ranked LASSI selections are, on average, slightly stronger than the parent, whereas those of every pretrained model are weaker. Structure and antigen input again give a modest improvement, with LASSI-struct exceeding LASSI-seq by 0.030 (95% CI 0.021–0.038) in *ρ* and 0.018 in AUPR.

### Performance increases with the number of training systems

To assess how performance depends on the amount of training data, we repeated the ten-fold cross-validation with LASSI-seq and LASSI-struct trained on between 5 and 80 systems, randomly drawn within each fold from its training systems. Each fold’s held-out systems were unchanged, so every training size is evaluated on all 111 systems, each scored by a model that has not seen its antigen or antibody (Fig. 4).

**Figure 4.**
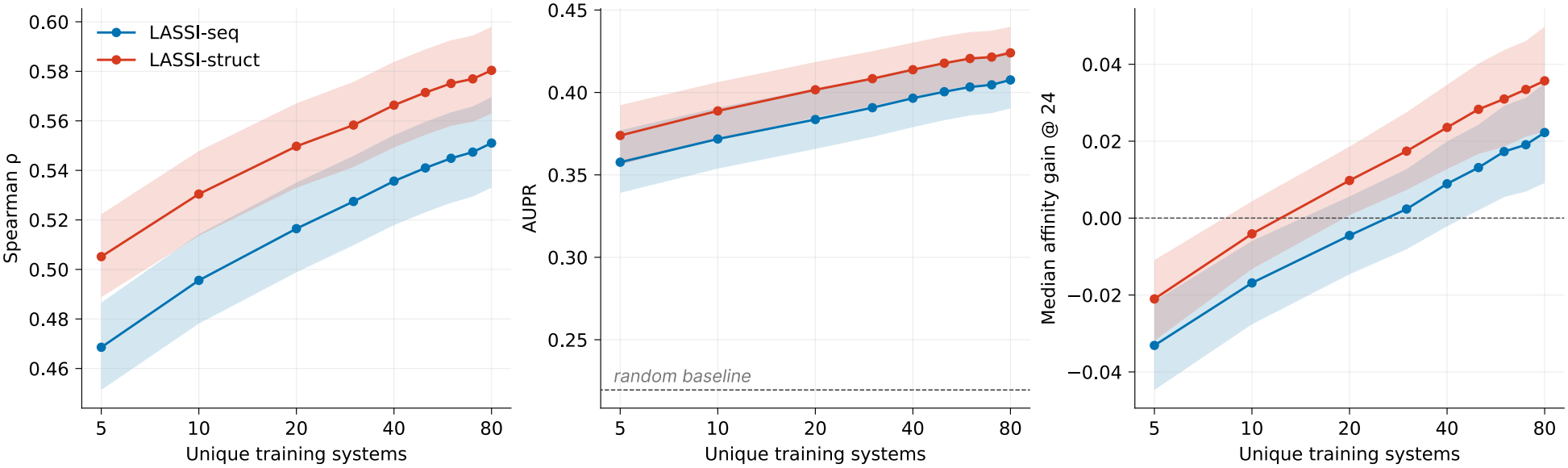
LASSI Learning Curves. LASSI-seq (blue) and LASSI-struct (red) were trained on between 5 and 80 randomly selected training systems and evaluated on held-out systems, using the same metrics as Figure 3: Spearman correlation, AUPR (with the dashed line marking the chance level), and median measured affinity gain among the 24 top-ranked variants. Points show the mean across held-out systems among 30 nested random selections at each training size. Shaded regions show 95% bootstrap intervals over held-out systems, clustered by antigen, and over training draws. Hyperparameters and the holdout validation systems used for early stopping were held fixed across training sizes.

Performance increases monotonically with the number of training systems on all three metrics. From 5 to 80 systems, *ρ* increases from 0.47 to 0.55 for LASSI-seq and from 0.51 to 0.58 for LASSI-struct; AUPR increases from 0.36 to 0.41 and from 0.37 to 0.42; and the median affinity gain among top-ranked variants rises from *−*0.03 and *−*0.02 to 0.02 and 0.04 (log_10_ *K*_D_ nM). Performance increases close to linearly with the logarithm of the number of training systems (*R*^2^ = 0.99 for both models), corresponding to an increase in *ρ* of 0.020 (95% CI 0.019–0.022) for LASSI-seq and 0.018 (95% CI 0.017–0.020) for LASSI-struct with each doubling of the training data corpus. LASSI-struct, incorporating antigen and structure information, outperforms LASSI-seq at every training size, by 0.037 in *ρ* at 5 systems and 0.029 at 80.

### Models trained on AlphaSeq transfer to orthogonal binding assays

To test whether these models transfer to independent systems and assays, we assembled antibody variants from SKEMPI 2.0 [28], a curated database of affinities for mutants of protein complexes. We used entries measured by biophysical assays (SPR, ITC, or KinExA) and kept variants with substitutions in the antibody variable domains, at most five substitutions each, and both a mutant and a wild-type affinity. Treating each PDB entry as one system, we retained the 22 systems with at least six distinct variants (405 variants in total, 8–43 per system). Most variants are single substitutions (314), 63% of them to alanine, and 31% bind more tightly than the parent.

Some of these systems overlap with the AlphaSeq training data: nine of the 22 share an antibody (at least 0.95 similarity in both variable chains) or an antigen (at least 90% identity over at least 50 residues) with an AlphaSeq system. To remove this overlap, we retrained LASSI-seq and LASSI-struct after dropping 13 of the 111 original systems (11% of training variants), to remove potential leakage. We compared these models with two pretrained baselines: ESM2 650M, the strongest antibody-only protein language model in Fig. 3, and ProteinMPNN with the complex structure, the strongest pretrained baseline overall. Neither baseline was trained on AlphaSeq data, so neither needed retraining.

With so few variants per system, we assessed ranking with all-pairs concordance in place of the Spearman correlation used for the main modeling evaluations. Concordance is the fraction of variant pairs with different measured affinities that a model orders correctly, so 0.5 indicates chance; it makes direct use of every pair and represents the probability that the model correctly identifies the stronger of two variants. We computed it within each system and averaged across systems with equal weight, because in deployment a model ranks the variants of one antibody–antigen system at a time: what matters is the ordering within a system, not how variants of one system compare with variants of another, which a pooled correlation would conflate. Only the models trained on AlphaSeq perform significantly better than random on these external systems (Fig. 5). LASSI-struct (mean concordance 0.64, 95% CI 0.60–0.68) and LASSI-seq (0.61, 95% CI 0.55–0.67) exceeded chance across systems (Wilcoxon signed-rank test against 0.5, *p <* 0.005 for both) and ordered variants better than chance in 20 and 17 of the 22 systems, respectively. In contrast, ProteinMPNN (0.53, 95% CI 0.45–0.60; 14 of 22 systems; *p* = 0.37) and ESM2 (0.52, 95% CI 0.46–0.58; 12 of 22; *p* = 0.54) were not distinguishable from chance. Mean Spearman correlations gave the same ordering (0.36, 0.31, 0.09 and 0.08).

**Figure 5.**
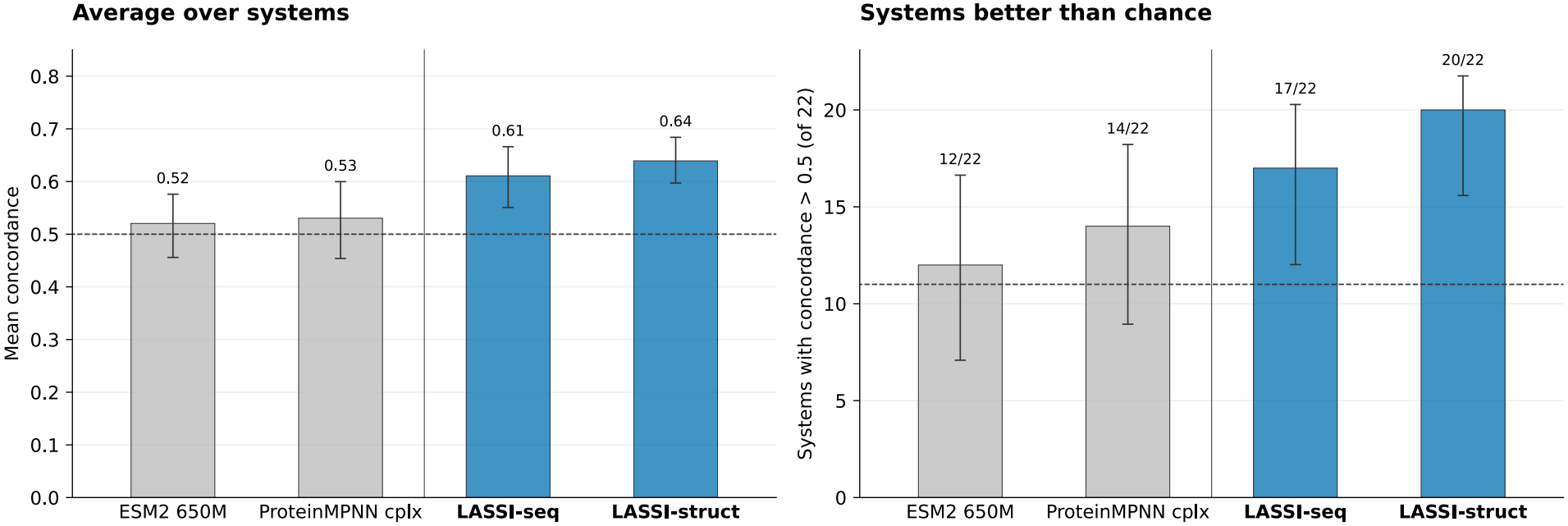
Evaluation on Orthogonal Binding Data. Mean all-pairs concordance (left) and the number of systems with concordance above 0.5 (right) across 22 antibody-antigen systems from SKEMPI 2.0 (405 variants with at most five substitutions, 8 to 43 per system) with parent-relative affinities measured by SPR, ITC, or KinExA. Concordance is the fraction of variant pairs with different measured affinities that a model orders correctly within a system, so 0.5 indicates random chance and higher values indicate better ranking. Systems are weighted equally, dashed lines mark random chance, and error bars are 95% bootstrap intervals over systems (left) and exact binomial intervals (right). ESM2 650M and ProteinMPNN with the complex structure are applied zero-shot. LASSI-seq and LASSI-struct (bold) are model checkpoints retrained on AlphaSeq data after removing 13 systems to address potential leakage.

## Discussion

Antibody discovery methods do not guarantee that candidates have the desired, therapeutically attractive properties required for clinical applications, such as strong affinity. This is especially true of novel *in silico* approaches to discovery, where despite increasingly higher experimental hit rates, weak binding among hits is common [4, 7, 30, 31], possibly due to the absence of the affinity maturation or iterative enrichment processes inherent to traditional *in vivo* and *in vitro* antibody discovery protocols [32–34].

Although supervised models have demonstrated strong predictive performance in variant effects for a known system [14], their performance often degrades on antibody-antigen pairs that are out-of-distribution/unseen in the training set. In practice, this limits model transferability to a small handful of the most promising candidates after an initial discovery campaign or invites a larger commitment to generate further *in vitro* data.

Such methods are therefore incompatible with *de novo* or novel computational discovery pipelines intended to pre-screen candidate designs, as no prior binding affinity data may exist. We believe that the ability to tune antibodies *in silico* towards a local optimum for binding affinity will greatly improve the quantity and quality of hits arising from *de novo* antibody design. However, there is a paucity of systematically generated mutational data of antibodies and its corresponding effects on affinity in the literature to enable such generalized tuning.

To address this limitation, we generated 107,675 quantitative affinity measurements across 111 antibody-antigen systems and used them to train models for generalizable prediction of antibody variant affinity. Models trained on these data substantially outperformed pretrained sequence- and structure-based baselines: our best model, LASSI-struct, achieved a mean Spearman correlation of 0.58 on held-out systems, an absolute improvement of 0.212 over complex-conditioned ProteinMPNN, the strongest pretrained baseline tested. Performance increased log-linearly with the number of training systems, by roughly 0.02 in *ρ* per doubling, with no plateau at the largest size examined (80 systems). This scaling held for both LASSI-struct (an antigen- and structure-informed model) and LASSI-seq (an antibody- and sequence-only model), demonstrating that the benefit of additional data replicates across input representations. These results suggest that large, diverse collections of experimental affinity landscapes can provide the training dataset needed to effectively predict antibody variant effects without system-specific supervision, marking a promising first step toward computational lead optimization.

To summarize, our present contributions are threefold. First, we use AlphaSeq to characterize local affinity landscapes with diversity in both residue position and amino-acid identity, measuring approximately 1,000 variants per system across 111 antibody-antigen systems. This dataset provides dense measurements of individual landscapes and, to our best knowledge, represents the largest existing collection of such variant effect data associated with experimental structure. Second, we leverage these data to benchmark a broad range of commonly used unsupervised zero-shot approaches, including protein language models, antibody-specific language models, inverse-folding models, structure-conditioned models, and models trained on stability data. These comparisons show that pretrained model likelihoods as well as model-predicted stability scores contain useful but limited affinity signal: even the strongest pretrained models generally rank variants only modestly well, and their highest-ranked variants remain weaker than the parent on average. Finally, we demonstrate that training directly on experimental affinity landscapes substantially improves performance on unseen antibodies and antigens, and that improvement scales predictably with the number of training systems. We also validate that models trained on these data exhibit predictive signal on orthogonal biophysical assays for binding affinity.

The most promising application of such local-affinity models is direct integration into *de novo* design pipelines, where designs are optimized *in silico* before experimental testing, increasing the likelihood of high-affinity binders in the first screen. Generative design methods produce structurally plausible protein complexes but are insensitive to subtle sequence perturbations that can have drastic effects on affinity [6, 35, 36], so these local refinement models may help avoid or rescue “near-miss” designs. Beyond pure affinity optimization, initial hits frequently require optimization of properties such as expression, stability, aggregation, and humanization/immunogenicity. In these settings, an effective affinity model could identify substitutions that are unlikely to disrupt the desired interaction, allowing other properties to be optimized while maintaining binding. Avoiding strongly deleterious mutations may therefore be as practically important as identifying the relatively small number of mutations that directly improve affinity.

Our study is not without limitations. First, the present dataset consists only of single-amino-acid substitutions. Although these measurements densely characterize the local neighborhood around each parental antibody, they do not capture epistasis between mutations and therefore may not predict the effects of combining individually promising substitutions. Second, our dataset and training recipe are built around parental antibodies that already bind; extending these data and our evaluations to weak and non-binding starting points is a natural next step. Third, our modeling approach relies on affinity relative to a designated parental antibody, which may incur a bias that the parental anchor is a functional, stable antibody. Fourth, AlphaSeq uses a yeast-based expression and interaction assay, which may not reproduce all biophysical contexts relevant to therapeutic development. Poorly expressed proteins and proteins requiring mammalian post-translational modifications may produce false negatives or behave differently in downstream experimental formats. Finally, while our best model substantially outperforms the best unsupervised zero-shot baseline, performance in this setting remains below what guided optimization achieves when candidate-specific training data are available [12–19], indicating that far more training data and/or better models will be necessary before effective lead optimization can be fully moved *in silico*.

In summary, zero-shot prediction of antibody variant affinity is important for affinity maturation and *de novo* design, but current models for local affinity prediction are limited by the availability of large-scale, high-quality, training data. Our results show that generalizable prediction of antibody variant effects is possible in a zero-shot context, with consistent model improvement as additional antibody-antigen systems are added, and with no clear plateau over the range examined. As *de novo* design methods continue to improve at producing initial binders, experimentally grounded affinity models could help close the remaining gap between generating a weak hit and generating a desirable therapeutic candidate.

## Methods

### Experimental Data Generation

To generate large-scale affinity data, AlphaSeq experiments were performed as previously described [29, 37]. Briefly, plasmids encoding yeast surface display cassettes were constructed and linearized for integration into the yeast genome. To generate scFv libraries, a multiplexed gene fragment pool or oligonucleotide pool ordered from Twist Bioscience (South San Francisco, CA) was PCR amplified and inserted into pSYNAG vectors using Gibson assembly. The resulting assembled plasmids were linearized by PCR amplification to generate fragments for transformation. Parental MATa and MATalpha AlphaSeq yeast strains were co-transformed by electroporation with a mixture of the linearized DNA library fragments and a library of random barcode fragments to link each library member with multiple barcodes. To map DNA barcodes and library sequences, fragments containing the genes and associated DNA barcodes were PCR amplified from the yeast libraries and sequenced using a GridION sequencer from Oxford Nanopore Technologies (Oxford, UK). Library-on-library AlphaSeq assays were performed for each campaign by combining MATa and MATalpha libraries in YPD media with a low concentration of Tween 20 and incubating for 16 h. Control yeast strains with known interaction affinities were included as standard controls. Following induced recombination to link MATa and MATalpha barcodes on a single chromosome, the barcode locus was PCR amplified and sequenced using an Illumina NextSeq 500. Sequencing data were analyzed to identify MATa and MATalpha barcode pairs, normalized based on haploid frequencies, and assigned estimated affinities using a linear regression derived from the control strains.

### AlphaSeq Data Processing

We removed negative-control strains and kept only measurements of each variant against its cognate antigen, so that each system comprises one parental scFv, its antigen, and its single-substitution variants. Affinities are on a log_10_ *K*_D_ nM scale in which lower values indicate stronger binding. For each variant, delta affinity is its affinity minus the median affinity of the parental replicates for the same system and chain (heavy or light), so that negative values indicate binding stronger than the parent. Variants that received no affinity measurement were excluded from modeling and evaluation.

For cross-validation, we partitioned the 111 systems once into ten folds and used the same folds for every model. Systems that share an antigen were assigned to the same fold (67 antigens, 22 of them paired with more than one antibody, up to five). Because each parental antibody is paired with only one antigen, this also places every parental antibody in exactly one fold. Consequently, no measurement from a test system, its antigen, or its antibody is available during training or validation, so predictions are zero-shot with respect to the system being scored. We assigned antigens to folds deterministically, in order of decreasing number of systems and each to the fold with the fewest systems so far, which yielded folds of 11 or 12 systems. For fold *i*, fold *i* served as the test set and fold (*i* + 1) mod 10 as a validation set for early stopping. The remaining eight folds (88 or 89 systems) formed the training set. Pretrained baselines used no AlphaSeq data and were scored on all systems, so every model is compared on the same 111 systems.

For the scaling experiments, we subsampled the training systems of each fold and left its validation and test systems unchanged. For each fold, we selected a random permutation of its training systems and trained on the first *n*, with *n* = 5, 10, 20, 30, 40, 50, 60, 70, and 80, so that smaller training sets are subsets of larger ones within a draw. We repeated this with 30 independent, seeded permutations per fold, and LASSI-seq and LASSI-struct used the same draws. Every variant of a selected system was included. For each *n*, draw, and fold, we trained the model from scratch with fixed hyperparameters and scored the held-out fold as in the main cross-validation, so that every training size is evaluated on the same 111 systems.

### Structure Input Processing

Every structure-conditioned model used one fixed parental antibody-antigen complex per system, reused for all variants of that parent. For 107 systems, experimental complexes were curated from the PDB entry assigned to each antibody. Unresolved residues were left as gaps and not imputed.

We predicted complexes with ESMFold2 for three systems without a PDB entry and for one system (AB-0027) whose crystal structure lacked too many measured positions. Predictions used the parental scFv and antigen sequences, without an MSA or template. We generated 125 samples per system (25 seeds with five samples each, 20 model loops, 100 sampling steps). For the three systems without a PDB entry, we selected the sample with the highest ipTM. For AB-0027, we selected the sample with the highest DockQ against the resolved portion of the experimental complex.

For ESM3 and LASSI-struct, the scFv and antigen were concatenated with a chain-break token. Backbone coordinates (N, CA, C) were converted to ESM3 structure tokens and also supplied to its coordinate track. Residues lacking a complete backbone received the structure-mask token and zero confidence. For ProteinMPNN and ThermoMPNN, residues missing any backbone atom (N, CA, C, or O) were assigned the unknown amino acid and excluded from the structural context by the models’ coordinate mask.

### Pretrained Model Baselines

As pretrained baselines, we evaluated BLOSUM62 [38], four sizes of ESM2 (35M, 150M, 650M, and 3B parameters) [39], AbLang2 [40] using the paired heavy-light version, ProteinMPNN [22], and ESM3 [41] utilizing their likelihoods alone, as well as ESMFold2-Fast [30] using its ipTM score. For ESM2 we scored the scFv sequence, including the linker, and for AbLang2 we scored the paired heavy and light chain sequences after removing the linker. For both, the substituted position was masked and the model did not receive the antigen sequence. ProteinMPNN was evaluated using either the antibody in its bound conformation or the antibody-antigen complex. ESM3 was evaluated with antibody-only and antibody-antigen inputs, each with and without structure. Only the substituted antibody sequence token was masked for ESM3; available structure tokens remained visible.

All resulting scores were oriented so that lower values corresponded to stronger predicted binding. For BLOSUM62, we used the negative substitution score. For ESM2, AbLang2, and ESM3 we used the negative logit assigned to the mutant residue at the masked position. For ProteinMPNN we used the negative conditional log probability of the mutant residue given the backbone and all other residues. Antibody-only structure contexts were generated by removing the antigen from the parental complex without changing the antibody coordinates and therefore represent bound-conformation monomers rather than predicted apo structures. For ESMFold2-Fast, we generated three diffusion samples per variant, and we used the maximum model-reported interface predicted TM score (ipTM) across the three diffusion samples.

### Stability Models

We evaluated ThermoMPNN [42] and ESM3Δ*G* [27] using their released pretrained weights. Both models were evaluated using either the antibody in its bound conformation or the antibody-antigen complex. Antibody-only inputs were generated by removing the antigen from the parental complex without changing the antibody coordinates. For every variant, only the substituted antibody residue identity was changed, and parental coordinates and structure tokens were held fixed.

For ThermoMPNN we used the default pretrained checkpoint and its ProteinMPNN structural encoder, and predicted the mutant-minus-wild-type folding stability change for every tested substitution. The antibody-only context was considered the primary ThermoMPNN baseline. The complex context was treated as exploratory because ThermoMPNN was trained for single-protein folding stability rather than antibody-antigen binding. Four variants at one unresolved antibody position lacked a complete backbone and could not be scored by ThermoMPNN.

For ESM3Δ*G* we used an ensemble of the three released augmented checkpoints with the pretrained ESM3 1.4B backbone. For each checkpoint, the per-residue raw stability outputs were averaged to obtain a protein-level stability score, and the parent score was subtracted from the variant score. Missing backbone coordinates were represented using ESM3’s structure-mask token. We evaluated the complex and bound-conformation monomer scores independently.

### LASSI

LASSI uses ESM3 1.4B to represent each parent and variant. For LASSI-seq, the model receives the scFv sequence only, for LASSI-struct the model receives both the scFv and antigen sequence as well as the scFv-antigen complex as input, utilizing ESM3’s structure-token and structure-coordinate tracks. For both models we extracted antibody residue embeddings from layers 6, 12, 18, 24, 30, 36, 42, and 48; we train a separate model for each layer and ensemble them for a final model. For a given layer, we take the mean of the embeddings over the full antibody sequence and extract the embedding of the mutated position. To get the feature representation for the variant sequence, for both the mean pooled embeddings as well as the mutated position embeddings, we concatenate the following to get a parent-anchored feature representation: the variant embedding, the parent embedding, the difference of the variant and parent embedding, and the absolute value of the difference of the variant and parent embeddings. We then concatenate the parent-anchored feature representations of the mean pooled scFv sequence as well as the mutated embedding to get the final feature representation. Using the final feature representation, we train an MLP with two hidden layers of dimension 128 and 64, to predict the delta affinity with mean absolute error loss.

